# Not bits but steps: How entropy shapes typing times

**DOI:** 10.64898/2026.12.22.776012

**Authors:** Bastian Wiederhold, Pablo Vuletic, Eloisa Olschimke, Kay Thurley

## Abstract

Recent work argues that high-level human behavior is limited to a throughput of around 10 bit/s. Typing random symbol sequences seems like an ideal test of this claim: the higher the sequence’s entropy in bits, the more demanding its processing should be. In three tasks, participants typed complete sequences, identified the distinct symbols in the sequence, or counted their number, while the number of distinct symbols varied at matched entropies. As expected, times for typing sequences increased with entropy, but eye-tracking and keystroke analyses attribute this to visual scanning and key search rather than to a transmission limit. The latter two answer modes compress the required answer; a throughput account would predict that answer times become shorter and less dependent on input entropy compared to typing complete sequences. Instead, answer times did shorten only slightly and their dependence on entropy grew with compression. Computational modeling of the working-memory demand reproduces this entropy modulation. These results question the bit/s perspective on human behavior; we show that entropy-modulation alone does not support a bit/s bottleneck; rather input and task strategies must be considered at the same time.

## Introduction

Shannons’ theory of communication quantifies the information transfer from an input to an output signal. This mutual information is determined by the bits of information of the input that remain in the output and are not lost as noise^1^. As psychophysical experiments are based on stimuli and responses, measuring human performance in bits or as a rate of information processing in bits/s has a long tradition: for instance, both Fitts’ law, which quantifies the difficulty in pointing tasks,^2,3^ and Hick’s Law, which connects the increase in reaction time with the number of options in decision-making^4–6^, have information-theoretic formulations. More recently, performance of brain-machine interfaces has been measured by the rate of information transfer^7^. Interest has been further renewed by recent work^8^ and its followups^9,10^, which proposes that all human high-level processing converges to around 10 bit/s, whether reading, listening, object recognition or – more specifically – the motor skills required of a typist.

Here, we explore whether typed responses are limited by a bit/s bottleneck^11^. We asked participants to process random symbol sequences of varying difficulty – randomness quantified in bits, also known as entropy. To identify potential bottlenecks, we probed different ways of processing the sequences. The most straightforward output task is typing a presented sequence precisely and quickly (Sequence task). By asking participants to only extract the distinct symbols featured in a sequence (Set task) or just the number of distinct symbols (Cardinality task), we could reduce the required output. If throughput limits performance, one would expect answer times to become shorter and largely independent of entropy, as extracting the number of distinct symbols in a sequence involves sharp compression and much less communication of the input.

Answer times correlated with entropy in all tasks and this correlation was particularly pronounced for the tasks with compressed output. Using eye-tracking, key-stroke analyses and computational modeling, we show that in the Sequence task correlations of answer time and entropy are best explained by visual scanning and search for keys. In contrast, the increased influence of entropy with compressed output is caused by a scaling of the required operations in working memory. Thus, rather than bit/s, motor and working-memory limitations bound human performance in these tasks^12,13^. These findings illustrate that entropy modulation alone does not identify a bit/s bottleneck; rather the internal algorithm has to be analyzed.

## Methods

### Participants

A group of 57 adult human participants were tested (mean age: 24 years, range 18-60 years; 38 females). All had normal or corrected-to-normal vision. Participants received financial compensation for their participation. The study was conducted in accordance with the Declaration of Helsinki and approved by the ethics committee of the LMU Munich (Project No.: 26-0282). Participants were informed about the purpose of the study and provided their written consent to participate.

### Procedure

Experiments were done on a Windows 10 PC. Stimuli and responses were processed with PsychoPy v2025.1.1 (https://www.psychopy.org/). Eye tracking was done with a Tobii Pro Spark eye tracker, which provided gaze coordinates with respect to the computer screen at a sampling rate of 60 Hz (https://www.tobii.com/). Synchronisation between the behavioral experiment (i.e. PsychoPy) and the eye tracking has been achieved via lab streaming layer (LSL) with pylsl v1.17.6 (https://github.com/labstreaminglayer/pylsl) and LabRecorder v1.16.5 (https://github.com/labstreaminglayer/App-LabRecorder).

Three different experiments were conducted (Information processing I, Information processing II, and Entropy estimation). Some participants took part in all experiments. Most, however, only conducted a single experiment. In total, 34 of the participants completed the Information processing experiment I, on which our analyses focus; 21 completed Information processing II, and 24 completed Entropy estimation. Each experiment consisted of four experimental sessions. Each session had similar layout and took approximately 25 min for information processing experiments I and II, and 10 min for entropy estimation. Before the first session, participants received written instructions on the procedures of the experiment and their tasks. They were then seated in front of a computer screen at a position for the eye tracking to be functional (distance to the screen was approximately 50 cm). Proper eye tracking position was monitored by the experimenter during the whole session, and the participant was asked to correct position if necessary. The participant’s head was not fixated during the experiment, meaning they could move it, for instance, to look at the keyboard while typing. Responses were made on a standard computer keyboard. In six sessions, eye tracking was not properly recorded and hence not available for data analysis.

Each trial was initialized with an introductory screen, which explained in a single sentence the task that had to be fulfilled (Sec. Tasks and Figs. 1a, S3a & S4a). The message was color-coded for better discrimination. In addition, information about the accuracy in the previous trial was displayed. The participant decided when to proceed by hitting the ‘space’ bar of the computer keyboard.

**Figure 1.**
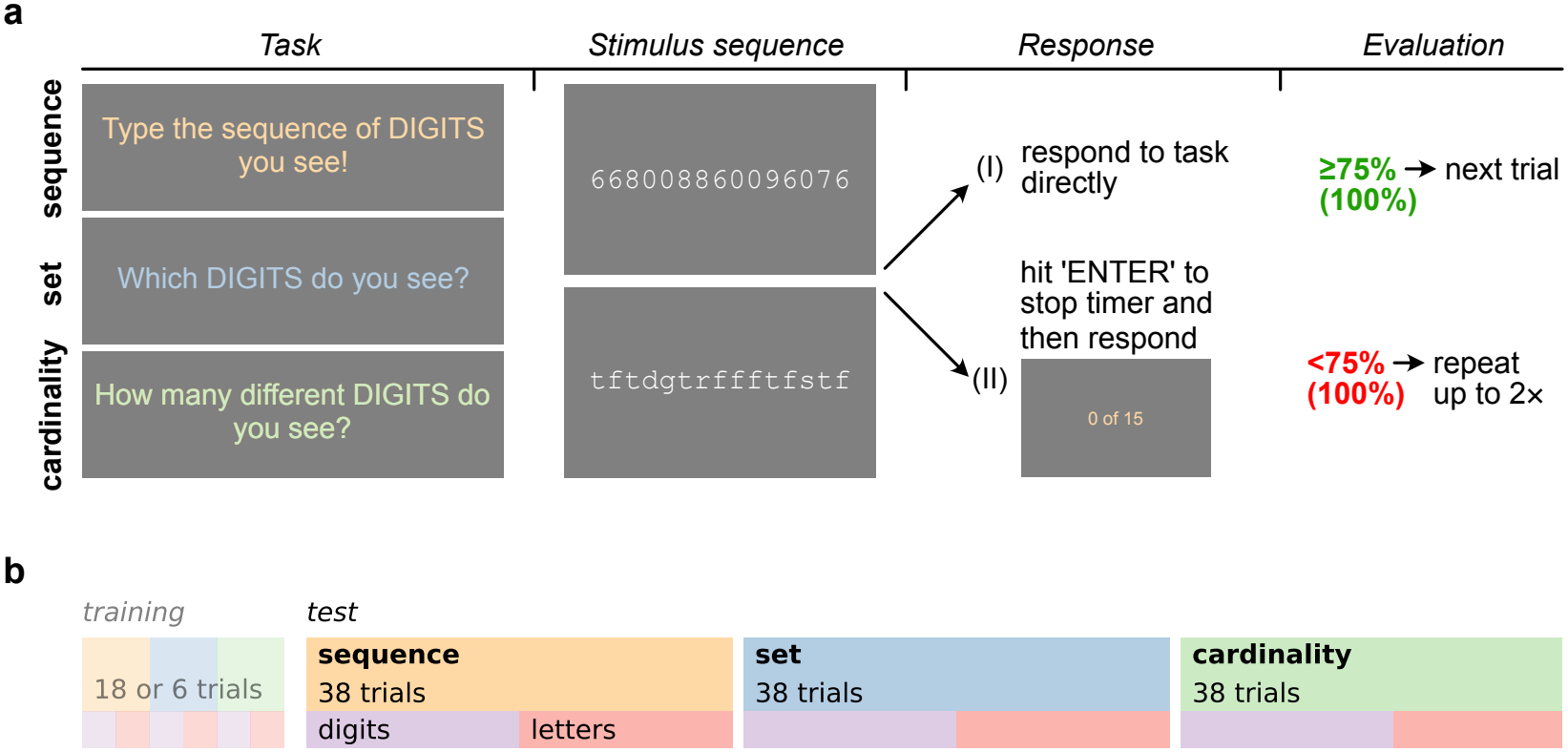
Information processing experiment I. (a) Trial sequence. A trial started with a message indicating the task to be fulfilled (for alphabetical trials, the word LETTERS instead for DIGITS appeared in the message). After the participant pressed the ‘space’ bar the stimulus sequence was displayed and the participant (I) either responded directly or (II) hit the ‘enter’ key to stop the timer and respond afterwards. In case (II), however, the stimulus sequence disappeared and only the count of symbols left to be typed was displayed; e.g. 15 in the Sequence task. A numerical and an alphabetical example sequence of 2 bit entropy is shown. If the response was ≥75% correct the next trail started, otherwise the trial was repeated up to 2 times. For the Cardinality task 100% correctness had to be reached. (b) Blocks of trials in an experimental session. Each session started with either 18 (1st session) or 6 training trials, covering each type of task and stimulus. In the subsequent test phase, 114 trials had to be done, 38 for each type of task with 19 for each stimulus type (i.e. digits or letters).

At the actual start of a trial, a sequence of numerical or alphabetical symbols was displayed (see Sec. Stimuli). These sequences were shown in Courier font to ensure consistent sizing with equal letter width across all sequences. Participants were instructed to work as quickly as possible while trying to answer accurately. Timing started when the stimulus sequence appeared on the screen and continued while answering (see Sec. Tasks for details). It was possible, however, to stop the timer and thus shorten the answer time by pressing the ‘enter’ key. In that case the sequence stimulus disappeared from the screen, but it was displayed how many symbols were still left to be typed; e.g. 15 in the Sequence task. In the information processing experiments a number of participants used the ‘enter’ option. This shortened their answer times but had no effect on performance. More details can be found in Figs. S10-S17. In the entropy estimation experiment only three participants used ‘enter’ consistently because the answer required pressing only one number key. A trial was repeated if accuracy was below 75% or 100% (see Sec. Tasks for details) to maintain a high motivation of the participants. If the response was below the accuracy threshold more than three times, the experiment proceeded with the next stimulus sequence. Only few percent of the trials had to be repeated in information processing experiments I and II. For entropy estimation 13% of the trials had to be repeated at least once and 6% twice. There was no difference between numerical and alphabetical trials in terms of necessary repetitions. Only the response to the first presentation of a stimulus sequence was analyzed, even when the trial had to be repeated.

An experimental session started with training trials to prepare participants for the task. In the training trials, participants saw how many symbols were still left to be typed. Training trials were excluded from the analysis. In the first session of the information processing experiments (Fig. 1 and Fig. S3), 18 training trials were given (3 for each task and stimulus type, i.e. Sequence digits/letters, Set digits/letters, Cardinality digits/letters) and in the later sessions 6 trials (1 for each task and stimulus type). In the entropy estimation experiments 14 training trials were given in each session, with 7 each for both digits and numbers. Here, sequences were ordered with increasing complexity.

In the test phase, which started after the last training trial, 114 trials had to be carried out. Figures 1b, S4b, and S3b give an overview of the blocks of trials in a session of the three different experiments. After an experimental session, participants were asked to report their strategies and to rate the difficulty of the experiment and their tiredness. We did not analyze the questionnaires here.

### Tasks

In information processing experiment I, three different types of tasks were used: Sequence, Set, and Cardinality (Fig. 1a). In the Sequence task, a participant had to reproduce the digits (numerical trial) or letters (alphabetical trial) of the stimulus sequence by typing them on the keyboard. To type digits either the normal number keys or the number pad could be used. The displayed message specifying the task read either “Type the sequence of DIGITS you see!” or “Type the sequence of LETTERS you see!”. The answer time was recorded until the last key was pressed, i.e. until 15 symbols were typed, unless the option of hitting ‘enter’ to stop the timer was used (see Sec. Procedure). In a Set trial, the different characters had to be identified. The displayed message was either “Which DIGITS do you see?” or “Which LETTERS do you see?”. The Cardinality task required to determine the number of distinct characters and was introduced by the message “How many different DIGITS do you see?” or “How many different LETTERS do you see?”. In both the Set and the Cardinality tasks answers were submitted by hitting the ‘space’ bar.

The tasks in information processing experiment II were similar. The experiment started with the Sequence task, but then altered Set and Cardinality tasks were given (Fig. S3a). Participants had to determine the symbol changes in the sequences and either report the symbol after the change (Changes set task) or the number of symbol changes (Changes cardinality task). The messages displayed were “Type the DIGITS that differ from the previous!” or “Type the LETTERS that differ from the previous!” and “How often do the DIGITS change?” or “How often do the LETTERS change?”.

Accuracy was measured as 1. the Damerau–Levenshtein distance between the stimulus and the reproduced sequence in the Sequence task, 2. the Dice-Sørensen coefficient for Set and Changes set tasks and 3. a simple correct-or-not for Cardinality and Changes cardinality tasks. To calculate these metrics, we used the textdistance package v4.6.2 (https://github.com/life4/textdistance).

In the entropy estimation experiment (Fig. S4), the task was to judge the complexity of the stimulus sequence on a scale between 0 (sequences with an entropy of 0 bits) and 6 (sequences with an entropy of 3 bits). Accuracy was measured by a simple correct-or-not metric as in the Cardinality tasks.

### Stimuli

In all experiments, stimulus sequences consisted of 15 characters, which were either Arabic digits or Latin letters. We chose empirical distributions of the stimulus sequences to span a range of different entropies, from 0.0, 0.5, 1.0 … to 3.0 bit. The entropy of a distribution is maximal if the contained symbols are uniformly distributed. Thus, at most log_2_(10) ≈ 3.32 bit could be reached with numerical symbols. As the Set and Cardinality tasks are directly related to the number of unique symbols featured in a sequence, we chose sequences with different numbers of symbols for a given entropy. For instance, sequences of length 15 with approximately entropy 2.0 can have 4 − 7 unique symbols. More details on the optimization and generation of the used stimuli are provided in the supplemental material.

## Results

### Compression of required answer increases dependency on entropy

Letting participants type symbol sequences of different entropies seems ideal to probe human behavior as an information channel. If there was a certain bit/s capacity in processing speed, one would expect answer time to strongly correlate with the entropy of a sequence. Indeed, answer times, as measured by the time it takes to type a sequence (Sequence task), are correlated with stimulus entropy in our experiments. Fig. 2a shows example data from an experimental session for one participant and alphabetical sequences. This result is in line with classical work on human information processing^4^. However, the correlation between entropy and answer times increased when we required the participant to count the number of unique symbols in the sequence (Cardinality task) instead of typing the sequence (Fig. 2a 1. column, 2. row). The answer times themselves are smaller on average for the Cardinality task, because it requires hitting fewer keys, i.e. fewer movements than in the Sequence task (cf. both panels in Fig. 2a 1. column and also Fig. S5a&c).

**Figure 2.**
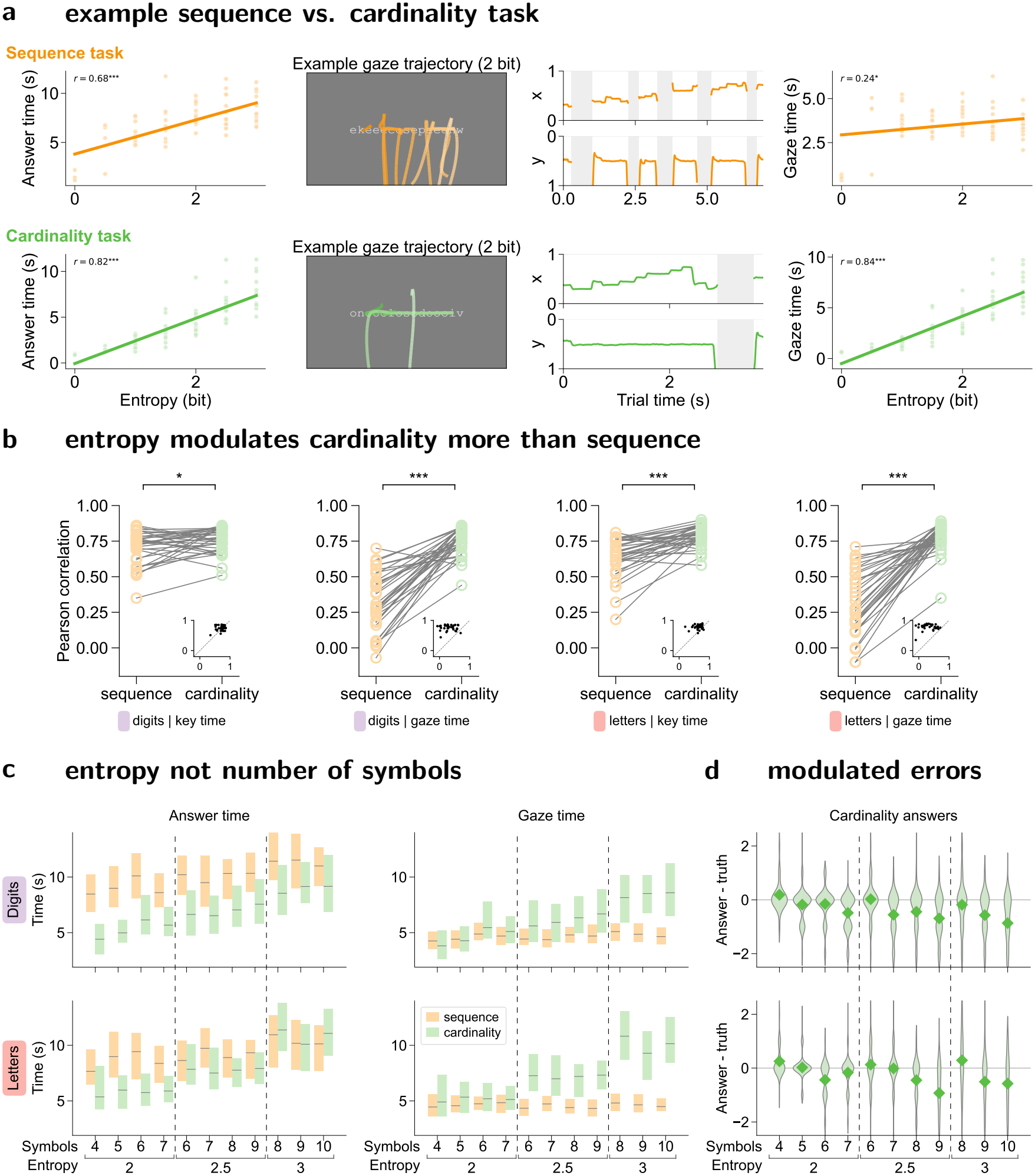
Compressed answers show a stronger dependence on entropy. (a) In the Cardinality task, answer times correlate more strongly with entropy than in the Sequence task. Data from participant I05. First column: Answer times in the Sequence and Cardinality task at different entropies. Single dots correspond to single trials, linear regressions are indicated by solid lines. Second & third column: gaze trajectory and the *x*- and *y*-coordinates of the trajectory show that participant tends to look on the keyboard. Fourth column: for the gaze-on-screen time, the differences in correlation are more pronounced. (b) Correlation between answer times and entropy for all participants. The correlation coefficients are always higher for Cardinality tasks versus the Sequence task and this effect is larger for the gaze than the answer times. The insets plot the correlation coefficients for the Sequence and Cardinality tasks against each other. (c) Also when answer times are pooled across participants their stronger correlation with entropy in the Cardinality task versus the Sequence task is apparent. This is the case for sequences of the same entropy having different numbers of symbols. The top row shows the results for digits and the bottom row for letters. In particular for gaze times in the Sequence task no correlation with entropy is visible. Instead, the mean gaze time is around four seconds regardless of entropy and stimulus type (i.e. digits/letters). In the Cardinality task, however, gaze time and entropy correlate. The bars indicate the interquartile range and the solid black lines the median. (d) Participants tend to overestimate the cardinality of sequences with a low number of symbols for a given entropy and underestimate the number of symbols if there are more than expect for a given entropy. Violin plots display the distribution of values, green markers the median. Panels c and d show only the entropy range 2-3 to ensure legibility.

The gaze trajectories of individual trials differ between the Sequence and the Cardinality task. During Sequence task trials, the trajectories exhibit many phases in which the participant looks down on the keyboard whereas in the Cardinality task the participant’s gaze showed a continuous left-to-right progression (Fig. 2a 2. & 3. column). We used the gaze trajectories to determine the cumulative duration of the period during a trial in which the participant faced the screen. This time is around four seconds in our experiments, largely invariant across entropy in the Sequence task except for zero-entropy sequences (sequences of identical symbols), for which it was much shorter^14^. In the Cardinality task, the screen was faced most of the time (Fig. 2a 4. column) and the gaze-on-screen times retain the positive correlation of answer times with entropy. Thus, most of the correlation with entropy in the Sequence task stems from participants’ searching for keys, while gaze-on-screen time is the main determinant for the Cardinality task.

Similar observations apply to the majority of participants and both numerical and alphabetical sequences. In comparison to the Sequence task, the Cardinality task exhibits stronger correlations with entropy, and the correlation increased further if the gaze-on-screen time is considered (Fig. 2b).

The same entropy can be realized using a different number of unique symbols. For instance, sequences with a length of 15 symbols and an entropy of 2 can be constructed of 4, 5, 6, or 7 different unique symbols. When designing our stimulus sequences we exploited this property and created sequences of different unique symbol count but same entropy. Even when we split the data for these different count sequences, the answer times still show the dependency on entropy. Again this phenomenon becomes more pronounced when considering gaze-on-screen times for the Cardinality task, but such correlations are absent for the Sequence task (Fig. 2c). Learning effects across sessions were minimal, such that we could pool results of individual participants (Fig. S5). We also pooled the data of all four experimental sessions as the overall behavioral characteristics did not show relevant differences between sessions. In some cases, significant differences could be observed (repeated-measures ANOVA), but in general, effect sizes were small to medium only and the pattern of changes did not reveal strong learning effects over sessions (Fig. S5).

In addition, the errors in the participants’ answers in the Cardinality Task are modulated by entropy. If there are fewer symbols than the average for the entropy, participants overestimate the cardinality, while they underestimate the number of symbols if there are more than expected for the entropy (Fig. 2d).

The above findings show that cognitive processing speed depends not only on the information content of an external stimulus but largely on how one has to respond to the stimulus. We next tried to understand why the Cardinality task depends so strongly on entropy. Did participants implicitly or explicitly learn to estimate the entropy of a sequence to then deduce the number of symbols? Information processing experiment II, in which we tasked participants with typing the sequences, identifying the symbol changes (e.g. in 6677 from 6 to 7) and counting the number of changes in a sequences, demonstrated that not every compressive process leads to increased entropy dependence. This experiment has a similar compressive structure as, again, the Sequence task conserves information, the symbol changes form a subset of the sequence characters, and counting these produces a number. While the cohort showed a similar correlation of answer times in the Sequence task, the answer times in the Changes Cardinality task exhibited no correlation with entropy (Fig. S8).

### Participants rely on working-memory based strategies

To test whether participants learn to assess the entropies of the stimulus sequences to then conditionally estimate the number of symbols, a separate control experiment was conducted, in which we asked participants to explicitly estimate the entropy of the stimulus sequences. This Entropy estimation proceeds faster than the observed Cardinality answer times and has a tendency to decrease for more complicated sequences, presumably as the scale ends (Fig. 3a). Additionally, participants’ gaze-times in the Cardinality task are consistently slightly slower than the corresponding Set times on sequences with the same entropy and number of symbols (Fig. 3b). This suggests that entropy estimation does not cause the observed dependencies and rather cardinality is deduced from the set participants identified.

**Figure 3.**
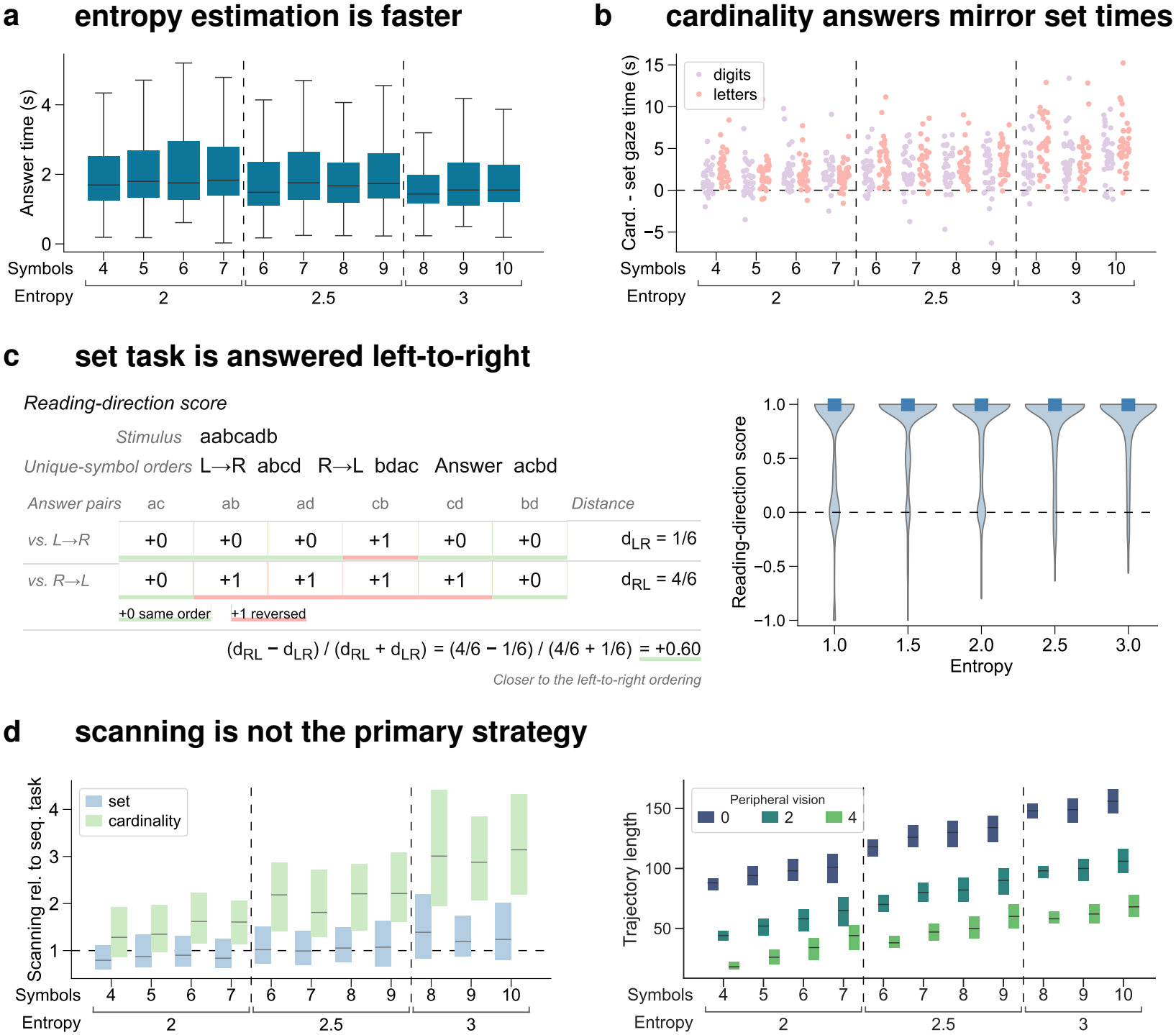
The Cardinality task is solved by identifying unique symbols similar to the Set task using working memory. (a) In a separate experiment, participants were much faster at just estimating the entropy of the sequence (see Supplementary Information), making it implausible that participants estimate entropy to then estimate the number of symbols. (b) Instead, average answer times of participants in the Cardinality task are consistently slightly slower than the corresponding average for the Set task. For each participants, entropy and number of symbols, we formed the average over the four recorded trials and subtracted the Set task from the Cardinality task average. Instances, in which Cardinality were faster than Set averages, were more common in digits than letters (44/12) and among three participants (I11, I18, I22). (c) Despite no prior instruction, the Set task was solved by identifying the unique symbols in the sequence from left to right, as answers are consistent with left-to-right (direction score 1) rather than right-to-left reading (direction score -1). The direction score is formed by producing the ideal answers for a left-to-right and right-to-left reader, adding +1 for each pair in the same order as in the ideal answers and normalizing the result by the number of pairs (see Supplementary Methods). (d) In principle, it would be possible to answer left-to-right consistent with minimal working memory use, by backtracking for every new symbol and checking whether it has appeared previously. Left panel: trajectory length by summing the *x*-increments over trials and normalized with the average value for the Sequence task. The data shows that the scanning strategy is not happening for the Set task, as trajectories are of similar length as in Sequence task in which a single left-to-right scan is performed. Cardinality behavior shows more backtracking presumably because of larger working memory load and a stricter success criterion (correct/not correct). Right: simulation of backtracking in a scanning strategy suggests a scaling with the number of symbols rather than entropy (see Supplementary Methods). Assuming peripheral vision, the trajectories get shorter, however, the general pattern remains.

In turn, how is the Set task being solved? Despite no prior instruction, the unique symbols participants identified where answered in a left-to-right direction (Fig. 3c). Theoretically, this answer pattern could be achieved by two different strategies and their combinations: 1. by scanning the sequence back- and forth; always comparing the new element to the previously seen elements; 2. by moving through the sequence and remembering the seen elements.

Summing all increments of gaze trajectories in *x*-direction illustrates that participants do not scan more in the Set task than in Sequence task, where they perform a single left-to-right sweep. This implies that the Set task is solved using the working-memory/familiarity strategy. There is more scanning for high-entropy sequences in the Cardinality task (Fig. 3d). Nevertheless, Cardinality times are consistently slower than the corresponding Set times and we thus suspect that there is no fundamental strategy change for high-entropy sequences in the Cardinality task. Instead, as the demand on working-memory rises^15^ and as the threshold to continue to the next round is stricter, only correct cardinality answers pass, participants scan more to reassure themselves. Accordingly, simulations of the trajectory length of scanning strategies for different peripheral ranges suggest that no clear modulation by entropies would emerge, if this was the main strategy (Fig. 3d right panel).

### Answer phenomena are predicted by working-memory demand

The left-to-right consistent answers in the Set task in combination with single left-to-right gaze pass suggest that working-memory/familiarity based strategies are employed for task solving. There are two failure modes of this strategy: Either a symbol occurring for the first time is not noticed as new, or a symbol, which had already been detected, is added to the answer a second time. Correspondingly, we found that the probability to recognize a symbol as new decreases depending on how many unique symbols have appeared previously and an increase in the probability to detect a symbol as new accidentally given the number of unique symbols since its last occurrence^16^ (Fig. 4a).

**Figure 4.**
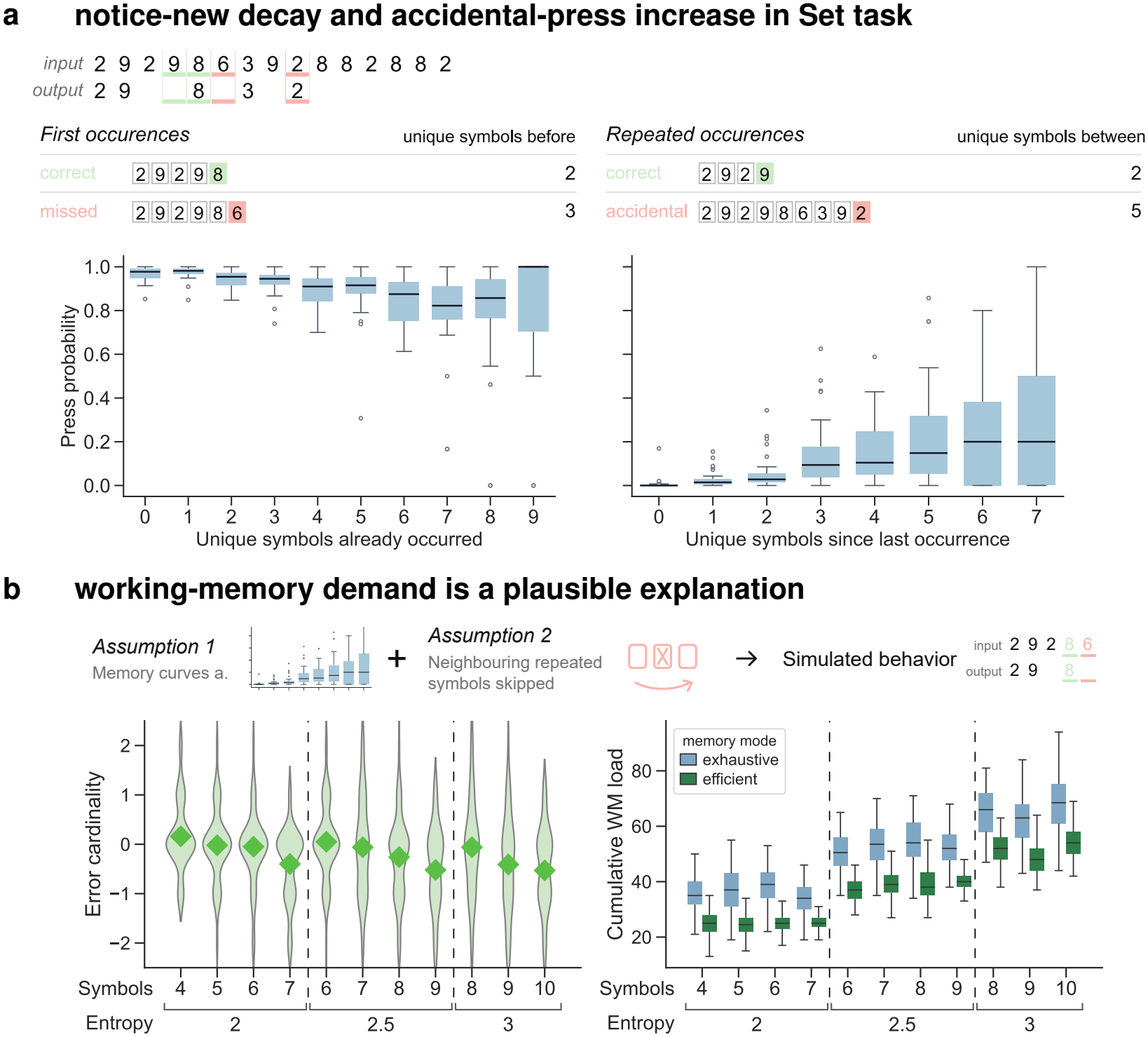
Working memory limitations are a primary driver of Cardinality answer times. (a) Memory forgetting curves constructed by considering accidentally noticed and repeatedly pressed symbols assuming left-to-right reading in the Set task. Left panel: the probability for participants to report a symbol as new declines with the number of symbols, which previously appeared in the sequence. At most ten symbols are featured in each stimulus. The increase of the press probability for high numbers of already occurred symbols originates from a general trend to detect the last symbol with high probability (see Supplementary Methods Fig. S1 and S2). Right panel: vice versa, the probability to erroneously report a symbol as new increases with the number of previously seen symbols. (b) Taking only the median forgetting curves and assuming that neighboring repeated symbols are treated as single symbols, the working-memory inaccuracies are able to explain entropy-dependent phenomena. Left panel: simulating 100 trials on the Cardinality task for each entropy and number of symbols, recovers the observed average deviations of participants answers from the true answers. Right panel: the cumulative number of necessary comparisons in working memory predicts the scaling of answers times with entropy observed in Fig. 2. This holds true both with exhaustive and self-terminating/efficient search^17,18^.

This finding provides further evidence for the idea that working memory is a major driving factor in this task – and is able to reproduce the observed dependency on entropy. We simulated answers to the Cardinality task using only the median empirical curves of both failure modes and treated equal neighboring symbols as a single symbol, as these instances are processed rapidly. The results recover the modulation of Cardinality errors by entropy observed above (Fig. 4b, left panel and cf. to 2d). If the are many unique symbols, some of the symbols are not noticed, while if there are a lot of repeating symbols, on average too many symbols are being counted.

Furthermore, under the same assumption, the number of comparisons to be made over the course of a trial is able to explain the observed dependence on entropy^12^. Crucially, simulations suggest that this finding is invariant under the precise assumed mechanism yielding entropy dependence both under exhaustive and self-terminating/efficient search^17,18^ (Fig. 4b, right panel).

## Discussion

While bit/s throughput accounts are a fascinating tool to compare human information processing to modern communication technology, we show, in line with earlier critiques^11,19^, that physical and psychological limitations can be more explanatory in experiments probing participants’ ability to interact with sequences of different entropy through typed responses. With the information processing experiment I, we provided a scenario in which the many-to-one compression of 15-symbol strings leads to strong entropy effects in answer times. Our analyses and experiments suggest that this is caused by limited dexterity in typing on a keyboard, increase in scanning at high cognitive demand and a scaling of the to-be-made comparisons in working memory with entropy^12^.

Answer times for typing a sequence displayed on a computer screen (Sequence task) correlate with entropy, but mostly because some participants tend to search for keys. Removing the key search time, answer times in the Sequence task are almost invariant under stimulus entropy, while compressive tasks based on identification of the unique symbols exhibit a clear modulation by entropy (Cardinality task & Set task). This seemed to raise the possibility of strategies based on priors over the number of symbols given the stimulus. However, we demonstrate that ultimately working-memory inaccuracies alone can account for error statistics and scaling of answer times.

The entropy of stimuli has been shown to play a role in a number of scenarios: when there is choice uncertainty^4,5^, in motor control^2^ or visual variability discrimination^20^. In the cognitive domain, entropy-related statistics have been particularly successful in surprisal theory of language processing^21^ or the compression and in accounts of chunking in short-term memory^22^. Entropy dependence might occur through mental processes that never compute information-theoretic quantities: Usher *et al*.^23^ reproduced Hick’s law with a race model of accumulating evidence. We propose that our experiments represent another example: our leading explanation is based less on the predictability of stimuli than on the observation that the demand of comparisons against the current symbols in working memory^12^ scale with entropy.

New symbols are noted most often at the start (left) of sequences; the probability decreases as the working-memory load increases progressing further to the right. However, the probability to detect a new symbol increases when nine unique symbols have been featured previously. This effect stems from a tendency to notice the rightmost new symbols of a sequence. This is reminiscent of serial position effects in free recall, in which participants tend to remember elements featured at the beginning and the end of sequences^24^. In our experiments, recency effects are unlikely as the complete stimulus is always visible; the effect might be caused by reduced visual crowding, as there are fewer flanking elements for targets at the end of the stimulus sequences^25–27^. Crowding could be supported if increased letter spacing removes the advantage.

Our experiments illustrate the conceptual difficulty of applying an input-output, mutual-information perspective to human behavior. For instance, models on decisions under uncertainty typically evaluate the quality of the evidence rather than bits of the decision^28^. The Cardinality task requires only a single decision between zero and ten, a multifold compression of the initial 15-symbol string. Yet arriving consistently at the cardinality requires processing of the same symbol several times: either through repeated scanning or by holding and comparing symbols in memory. Information processing and strategy/behavior are thus inextricably linked. Conceptually rigorous treatments capture input-strategy-output in a unified framework; our model could be interpreted as an instance in which the cost is working-memory demand^29,30^. If one preferred to truly quantify human cognition on a binary level, one would need to implement these framework using stochastic logic circuits^31^.

Follow-up experiments could avoid digits, because of the required dexterity and the two ways (number row or keypad) to enter digits even on the same keyboard. Using symbol-by-symbol presentation and answers while establishing clear inter-trial boundaries^32^ might make it easier to localize when and where working memory fails, and to relate behavior to working memory capacity^33^.

The low information rates found at the cognitive level in human beings^8,34^ are instructive in illustrating the contrast between our low-speed interaction as agents with this world and the high-speed molecular processing of our sensory organs. Nevertheless, our interaction with the world is not described well by a low-bandwidth channel of bits. Most of human behavior is not communication; models of specific mental processes such as working memory allow us to understand the world behind the summary statistic bit/s.

## Acknowledgements

We thank Christa Ackmann, Carina Bachner, Alia Fuchs, Emelie Meiler, and Siyuan Tong for assistance with data collection.

