## Supplementary information for "Not bits but steps: How entropy shapes typing times"

### Supplementary methods

#### Stimuli

Stimulus sequences consisted of $15$ characters, which were either Arabic digits or Latin letters. The entropy of the probability distribution of a sequence of symbols is maximal if the symbols are uniformly distributed, thus with numerical symbols, i.e. 10 symbols, at most $\log_2(10) \approx 3.32$ bit could be reached. We chose empirical distributions of the symbols contained in the stimulus sequences to span a range of different entropies, from $0.0, 0.5, 1.0$ ... to $3.0$ bit. For a given entropy, one can design sequences with different numbers of unique symbols. For instance, a sequence of length $15$ with an approximate entropy of $2.0$ can have $4 - 7$ unique symbols. These unique symbols may be combined at different counts (called *count sequences* below). We therefore created sequences with all different suitable unique symbol counts and presented them in the experiments. This served not only as a control but allowed us to test influences of the entropy and the symbol count.

Numerous estimators for the entropy of finite sample distributions exist[1]. For comprehensibility, we decided to use the empirical estimator for the generation of the sequences. The empirical estimator for a sequence $S = (s_n)_{1 \leq n \leq N}$ of length $N$ with symbol counts $C = (c_i)_{i \in I}$, where $I$ is the set of symbols, is

$$\hat{H}(S) = \hat{H}(C) = \sum_{i \in I} \frac{c_i}{N} \log_2 \left( \frac{c_i}{N} \right).$$

The empirical estimator ultimately depends on the counts $C$ and we chose to optimize count sequences directly. We searched for count sequences with entropies $G = 0, 0.5, 1, 1.5, 2, 2.5$ and $3.0$ by running the following Algorithm 1 for each target $G$ from $1000$ random initial count sequences. Conceptually, each iteration replaces one symbol of the sequences, and if this insertion brings the sequence closer to target entropy, it is accepted. The algorithm stops if the optimized entropy is within $\epsilon = 0.1$ of the target.

**Algorithm 1** Count sequence optimization towards entropy target

**Require:** Count sequence $C = (c_1, \ldots, c_n)$, entropy target $G$, tolerance $\epsilon = 0.1$
**Ensure:** $C^*$ with $|\hat{H}(C^*) - G| \leq \epsilon$

$C^* := C, \quad H^* := \hat{H}(C^*)$
**while** $|H^* - G| > \epsilon$ **do**
    Randomly pick distinct $i, j \in \{1, \ldots, n\}$ and set $C' := C^*$; $c'_i = c'_i - 1$, $c'_j = c'_j + 1$
    **if** $|\hat{H}(C') - G| < |H^* - G|$ **then**
        $C^* = C', \quad H^* = \hat{H}(C')$
    **end if**
**end while**
**return** $C^*$

Especially for entropy targets towards the center of the interval $[0, \log_2(10)]$, there are many count sequences within the tolerance $\epsilon = 0.1$. To cover the most distinct scenarios, we chose one count sequence per possible number of unique symbols. This search yielded $19$ count sequences in total listed in Table S1.

From a given count sequence, a stimulus sequence can be generated by allocating symbols to the counts and specifying the permutation. For instance, let us assume we want to create a sequence of only $8$ symbols and with a count sequence $C = (4, 3, 1, 0)$. Then for a set of symbols $(9, 8, 3, 6)$ or a second set $(4, 0, 6, 5)$, we would get

$$S = (9, 9, 9, 9, 8, 8, 8, 3), \qquad S' = (4, 4, 4, 4, 0, 0, 0, 6),$$

and after applying random permutations $\sigma$

$$\sigma(S) = (9, 3, 8, 8, 9, 8, 9, 9), \qquad \sigma(S') = (0, 4, 6, 0, 4, 4, 0, 4).$$

To ensure the comparability between numerical and alphabetical sequences, we used the same count sequences across the whole experiment. Each count sequences is featured once each in each block (e.g. Sequence task with digits). Per count sequence the same permutation is used per experimental session to ensure comparability across the Sequence, Set and Cardinality tasks within the session. The allocated symbols, however, are different across each block. None of the participants reported noting or capitalizing on these underlying statistical regularities.

| | **Count sequence** | **Entropy** | **Number of symbols** |
|---|---|---|---|
| 0 | (15) | 0.0 | 1 |
| 1 | (13, 2) | 0.5 | 2 |
| 2 | (8, 7) | | 2 |
| 3 | (12, 2, 1) | 1.0 | 3 |
| 4 | (12, 1, 1, 1) | | 4 |
| 5 | (7, 4, 4) | | 3 |
| 6 | (8, 5, 1, 1) | 1.5 | 4 |
| 7 | (10, 2, 1, 1, 1) | | 5 |
| 8 | (4, 4, 4, 3) | 2.0 | 4 |
| 9 | (5, 5, 3, 1, 1) | | 5 |
| 10 | (6, 5, 1, 1, 1, 1) | | 6 |
| 11 | (9, 1, 1, 1, 1, 1, 1) | | 7 |
| 12 | (5, 2, 2, 2, 2, 2) | 2.5 | 6 |
| 13 | (5, 2, 2, 2, 2, 1, 1) | | 7 |
| 14 | (5, 4, 1, 1, 1, 1, 1, 1) | | 8 |
| 15 | (7, 1, 1, 1, 1, 1, 1, 1, 1) | | 9 |
| 16 | (2, 2, 2, 2, 2, 2, 2, 1) | | 8 |
| 17 | (3, 3, 3, 1, 1, 1, 1, 1, 1) | 3.0 | 9 |
| 18 | (4, 3, 1, 1, 1, 1, 1, 1, 1, 1) | | 10 |

**Table S1.** List of all considered count sequences.

#### Data analysis

Data analysis and simulations have been done in Python v3.14 using the packages numpy v2.5, matplotlib v3.11, pandas v3.0, pinguoin v0.6, scipy v1.18. Generative AI was used primarily to create figures.

#### Eye-tracking

Gaze data from the Tobii eye tracker and the PsychoPy stimulus onset/offset markers were recorded together and synchronized in XDF files.

For each trial, we took the gaze samples between stimulus onset and offset and processed the left and right eye separately. Gaze positions were given in normalized screen coordinates between zero and one. Because of calibration offsets, we corrected the vertical gaze coordinate in each trial: we found the most frequent vertical position (the mode of a histogram with 0.01-wide bins) and shifted it to the screen center at 0.5. Isolated single missing samples, i.e. one missing sample with valid samples on either side, were filled with the preceding value.

A sample counted as on screen when its corrected vertical coordinate laid between 0.25 and 0.75. Samples outside this band, or missing ones, were treated as off screen, for example when the participant looked down at the keyboard or blinked. This splits each trial into continuous on-screen segments. Gaze-on-screen time was the sum of the durations of these segments, each measured from its first to its last timestamp.

X-tracking length was the total horizontal distance traveled by the gaze within on-screen segments: the sum of absolute differences between consecutive horizontal gaze coordinates, $\sum |x_{i+1} - x_i|$, in normalized screen-width units. No distance was counted across the gaps between segments. Both measures were computed for each eye separately and averaged across the two eyes for each trial.

#### Reading-direction score

We use a modified Kendall tau distance[2] to measure left-to-right consistency of answers. The distance is $1.0$ in case of pure left-to-right reading and $-1.0$ for right-to-left reading.

Let us consider the example from Fig. 3c of the main text. Suppose we have a stimulus sequence $aabcadb$ and task is to find and type all the unique symbols (i.e. the Set task). The participant answers $acbd$. A perfect left-to-right answer would have been $abcd$ and from right-to-left $bdac$. Going through all possible combinations and counting the misaligned pairs – the idea behind the Kendall tau distance – we get

| Answer pairs | ac | ab | ad | cb | cd | bd | Distance |
|---|---|---|---|---|---|---|---|
| vs. L→R | $+0$ | $+0$ | $+0$ | $+1$ | $+0$ | $+0$ | $d_{\mathrm{LR}} = 1/6$ |
| vs. R→L | $+0$ | $+1$ | $+1$ | $+1$ | $+1$ | $+0$ | $d_{\mathrm{RL}} = 4/6$ |

To get a measure that scales between $-1.0$ and $1.0$, we calculate from this the following score

$$S = \frac{d_{\mathrm{RL}} - d_{\mathrm{LR}}}{d_{\mathrm{RL}} + d_{\mathrm{LR}}} = \frac{4/6 - 1/6}{4/6 + 1/6} = 0.60 \ .$$

If the answer had been the perfect left-to-right read $abcd$, we would have gotten instead

| Answer pairs | ac | ab | ad | bc | bd | cd | Distance |
|---|---|---|---|---|---|---|---|
| vs. L→R | +0 | +0 | +0 | +0 | +0 | +0 | $d_{\mathrm{LR}} = 0/6$ |
| vs. R→L | +0 | +1 | +1 | +0 | +0 | +1 | $d_{\mathrm{RL}} = 3/6$ |

which yields

$$S = \frac{d_{\mathrm{RL}} - d_{\mathrm{LR}}}{d_{\mathrm{RL}} + d_{\mathrm{LR}}} = \frac{3/6 - 0/6}{3/6 + 0/6} = 1.0 \ .$$

For the perfect right-to-left answer $bdac$, we would get $S = -1.0$

| Answer pairs | bd | ba | bd | da | dc | ac | Distance |
|---|---|---|---|---|---|---|---|
| vs. L→R | +0 | +1 | +0 | +1 | +1 | +0 | $d_{\mathrm{LR}} = 3/6$ |
| vs. R→L | +0 | +0 | +0 | +0 | +0 | +0 | $d_{\mathrm{RL}} = 0/6$ |

$$S = \frac{d_{\mathrm{RL}} - d_{\mathrm{LR}}}{d_{\mathrm{RL}} + d_{\mathrm{LR}}} = \frac{0/6 - 3/6}{0/6 + 3/6} = -1.0 \ .$$

Note that the distance is able to capture whether a situation is ambiguous with respect to the reading direction. For instance, if the stimulus sequence is $999999939999399$ both left-to-right and right-to-left reading would yield the answer $93$ and indeed the distance returns zero. In our dataset, this is mostly the case for sequences with a limited number of symbols, as in $999999939999399$.

#### Visual scanning simulation

One can answer the Set task by moving from left to right through the stimulus sequence displayed on the computer screen and at each symbol go back through the already seen sequence until the same symbol is found or the beginning of the stimulus sequence is reached (backtracking). We illustrate this idea for the example stimulus sequence $abcadacb$, by counting the number of symbols one would have to scan backwards from the position of a particular symbol. To model peripheral vision, we set the required backtracking to zero if the distance from the current symbol to a previous symbol is within the window of peripheral vision.

| | a | b | c | a | d | a | c | b |
|---|---|---|---|---|---|---|---|---|
| 0-Symbol peripheral vision | 0 | 1 | 2 | 3 | 4 | 2 | 4 | 6 |
| 2-Symbol peripheral vision | 0 | 0 | 0 | 1 | 2 | 0 | 2 | 4 |
| 4-Symbol peripheral vision | 0 | 0 | 0 | 0 | 0 | 0 | 0 | 2 |

#### Memory curves in the Set task

We assumed that participants predominantly identify the unique symbols from left to right and aligned their answers with the stimulus sequences. For instance, if the stimulus sequence is $abcadeafgbah$ and the participant answers $abadefgah$, the alignment creates the following result

| Stimulus | a | b | c | a | d | e | a | f |
|---|---|---|---|---|---|---|---|---|
| Answer | a | b | | a | d | e | | f |
| Event | new | new | missed | accidental repeat | new | new | no output | new |
| Unique since last occurrence | | | | 2 | | | 2 | |

If the answer was instead $fa$, no alignment would be possible under the left-to-right reading hypothesis. We only considered answers for which left-to-right alignment was possible and grouped results by participants.

| Symbols | Trials | Alignable | Excluded | Alignable (%) | Excluded per participant (%), median (range) |
|---:|---:|---:|---:|---:|:---:|
| 1 | 262 | 248 | 14 | 94.7 | 0.0 (0.0–50.0) |
| 2 | 524 | 504 | 20 | 96.2 | 0.0 (0.0–18.8) |
| 3 | 524 | 489 | 35 | 93.3 | 6.2 (0.0–25.0) |
| 4 | 786 | 630 | 156 | 80.2 | 16.7 (4.2–44.4) |
| 5 | 524 | 401 | 123 | 76.5 | 18.8 (0.0–56.2) |
| 6 | 524 | 367 | 157 | 70.0 | 25.0 (6.2–75.0) |
| 7 | 524 | 324 | 200 | 61.8 | 37.5 (0.0–87.5) |
| 8 | 524 | 310 | 214 | 59.2 | 43.8 (0.0–75.0) |
| 9 | 524 | 258 | 266 | 49.2 | 46.9 (6.2–100.0) |
| 10 | 262 | 130 | 132 | 49.6 | 50.0 (0.0–100.0) |
| All | 4978 | 3661 | 1317 | 73.5 | 25.7 (7.9–53.5) |

**Table S2.** Responses retained after excluding those that could not be aligned to the stimulus sequence, by number of distinct symbols.

#### Simulation of working-memory demand

We used the median memory curves of Fig. 4 in the main document, which describe the probabilities to either not notice a symbol as new or accidentally repeat a symbol, for simulating participant behavior. To calculate working-memory demand, only positions with symbol changes were considered, i.e. neighboring equal symbols were considered to be a single symbol. We used the previously outputted symbols in a trial as the elements contributing to working-memory load. In the exhaustive regime, to calculate the cumulative working-memory load the number of contained elements before any symbol change position was summed. In the self-terminating/efficient regime, we additionally assumed that the serial-comparisons for already seen symbols stopped once the symbol was encountered in working-memory, leading to strictly lower cumulative loads than in the exhaustive regime.

### Supplementary figures related to noticing new symbols in the Set task

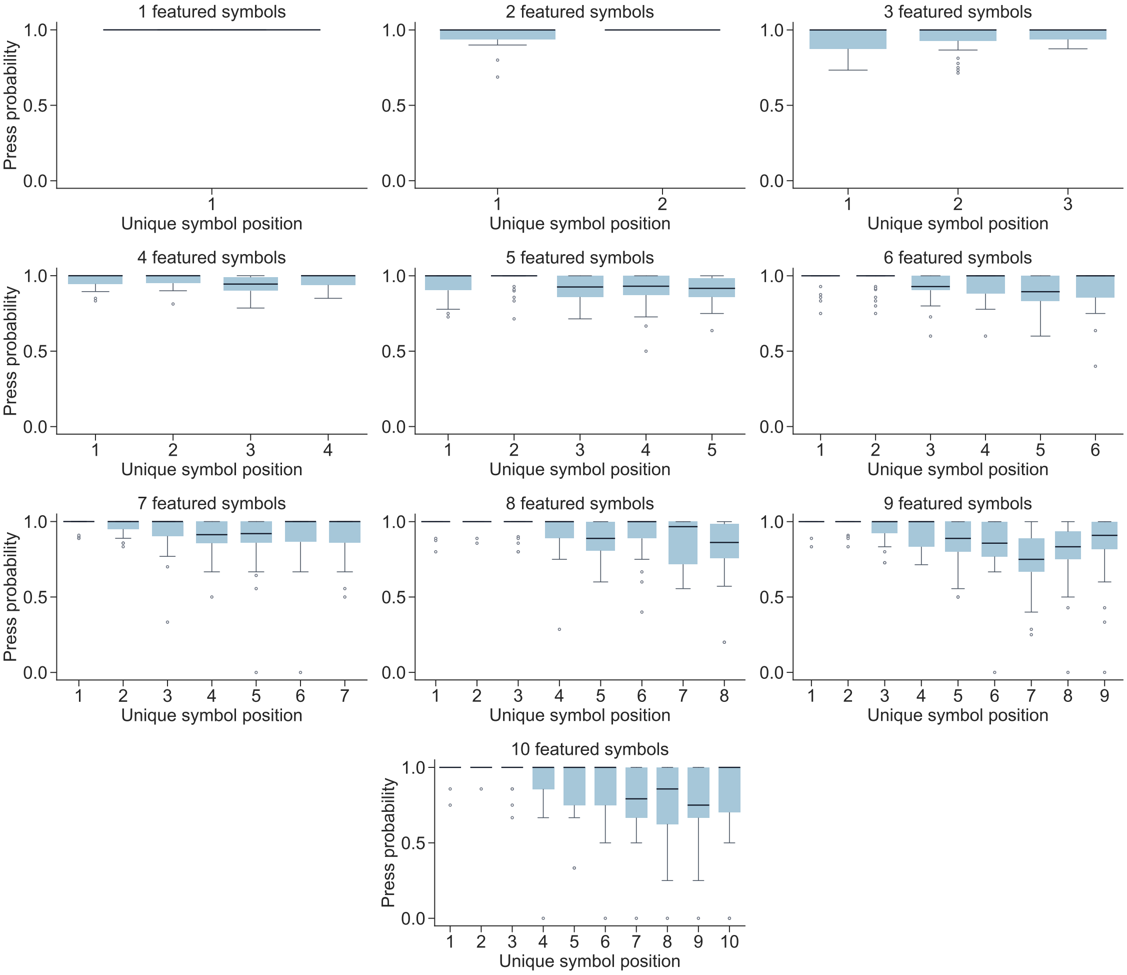

**Figure S1. Detailed notice-new-symbol curves for the information processing experiment I.** Segregating the data from Fig. 4 of the main document by the number of symbols featured in the sequences reveals that participants tend to notice new symbols more often at the end than in the penultimate positions of the sequences - see also Fig. S2.

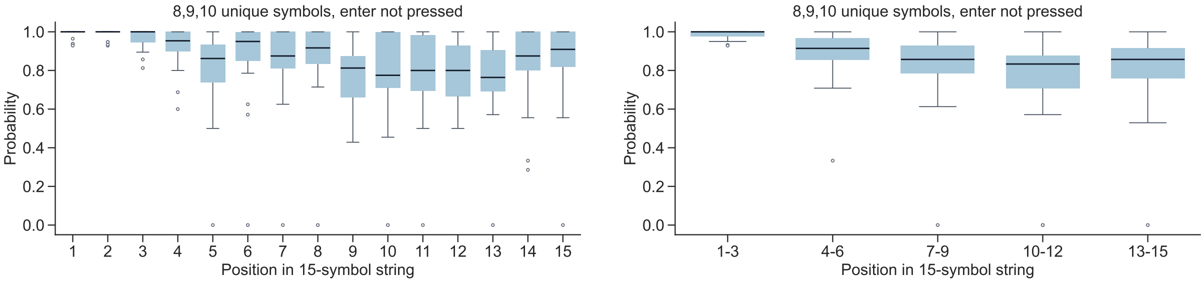

**Figure S2. New symbol detection probability by position for the information processing experiment I.** Shown is the probability to detect a new symbol as new at each of the different positions in the 15-symbol string for sequences which contain eight, nine or ten different symbols. New symbols in position 14 and 15 are noticed more often than such in earlier double-digit positions.

### Additional experiments and tasks

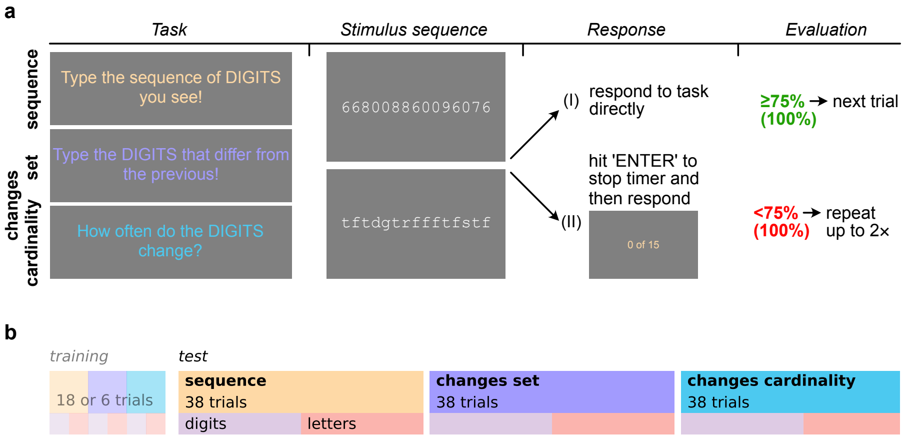

**Figure S3. Information processing experiment II.** The experiment was very similar to information processing experiment I, except for the tasks in the Changes Set and Changes Cardinality parts (cf. Fig. 1). (a) Course of a trial. (b) Blocks of trials in an experimental session.

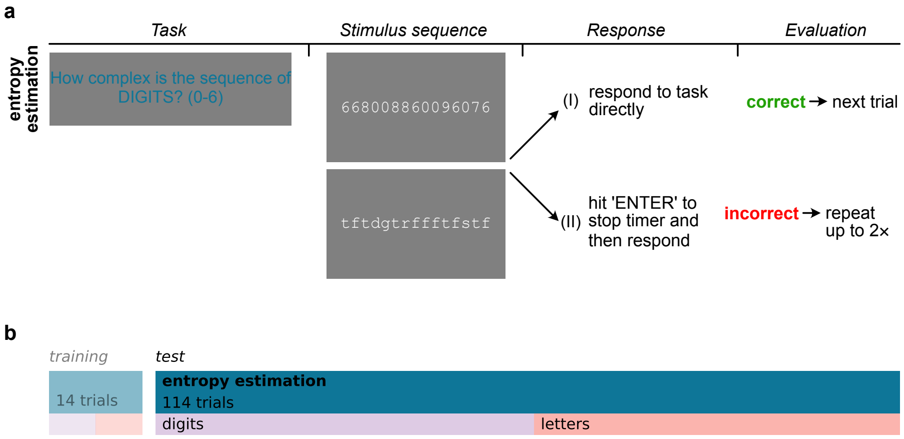

**Figure S4. Entropy estimation experiment.** (a) Stimulus sequences had to be judged for their complexity and mapped to a scale ranging from 0 (for 0 bit sequences) to 6 (for 3 bit sequences). The course of a trial was similar to the information processing experiment I (see Fig. 1a). However, the next trail was only started for correct responses, otherwise the trial was repeated up to 2 times. (b) Blocks of trials in an experimental session. Each session started with 14 training trials in which sequences of increasing complexity were presented (7 for each digits and letters). In the subsequent test phase, 114 trials had to be done with 57 for each stimulus type (i.e. digits or letters).

### Supplementary figures related to behavioral analysis

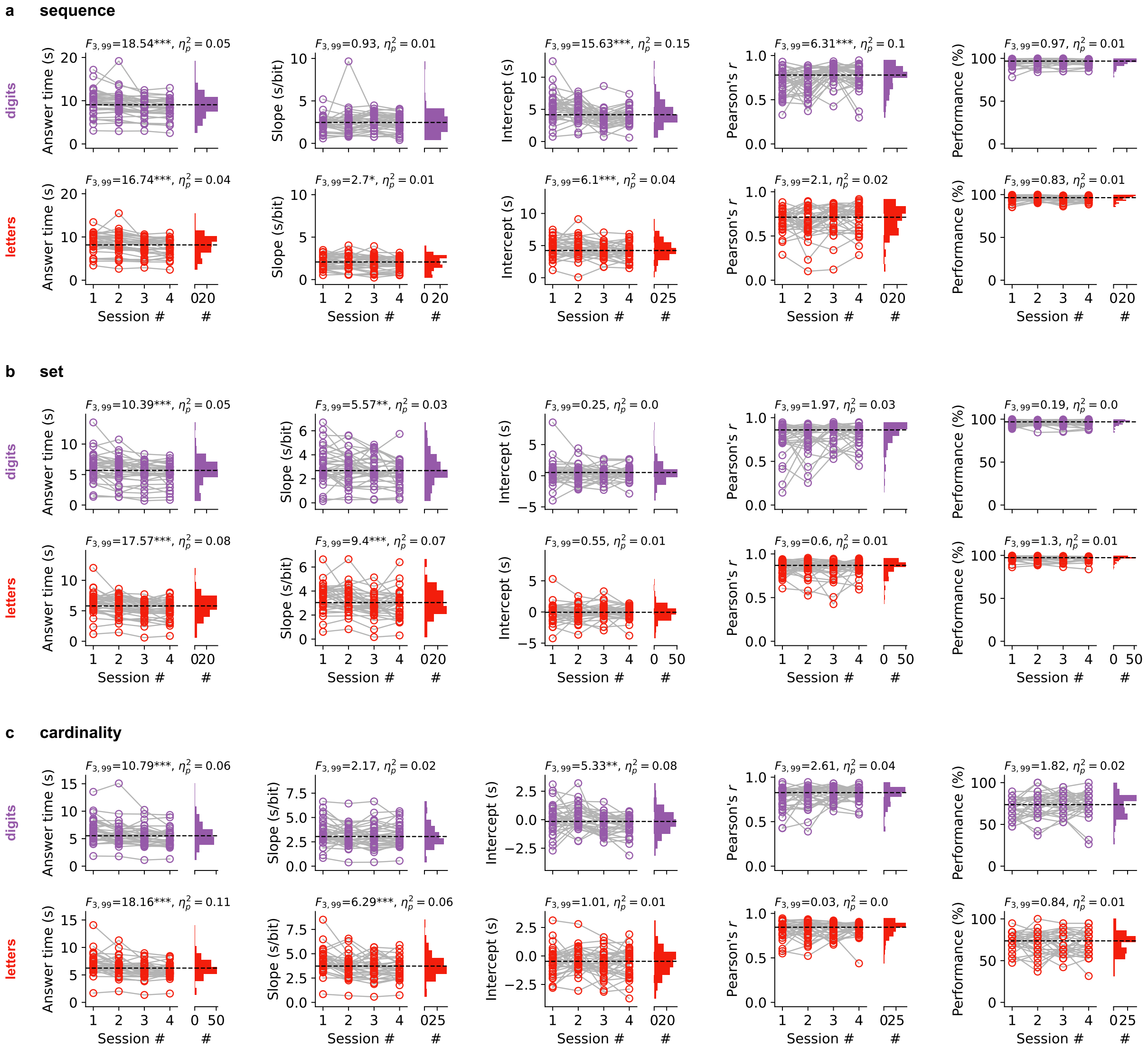

**Figure S5. Behavior in the information processing experiment I.** Answer times and performances for all participants in the information processing experiment I for numerical (upper panels) and alphabetical trials (lower panels) in (a) Sequence, (b) Cardinality, and (c) Set task. Answer times are characterized by the average answer time in the first panels, and by the slope and intercept of linear fits as well as Pearson's $r$ of the entropy-answer time relation in the following panels. Data are displayed for every session, data points for one participant are connected by solid gray lines. Histograms combine the data for all sessions. The black dashed lines give the median over participants and sessions. Above each panel the $F$-statistic for repeated measures ANOVA between sessions and the generalized eta-square effect size is provided. Significance is indicated by stars.

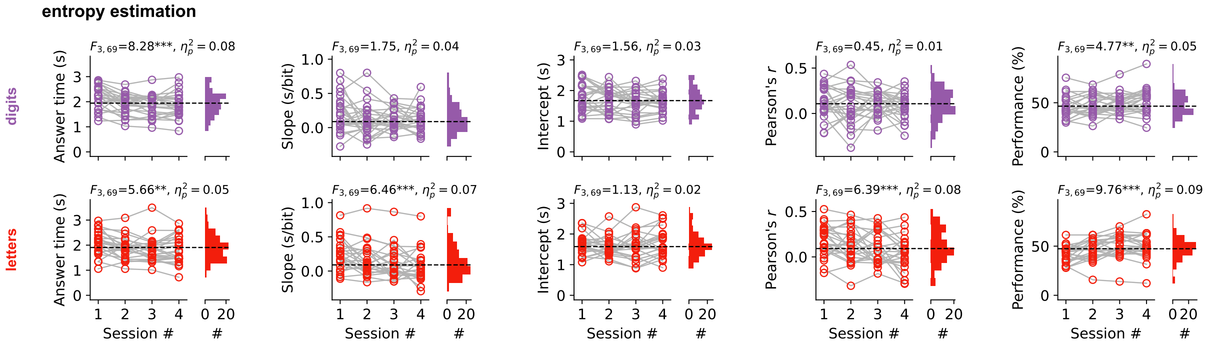

**Figure S6. Behavior in the entropy estimation experiment.** Answer times and performances for all participants in the entropy estimation experiment. Visualization as in Fig. S5.

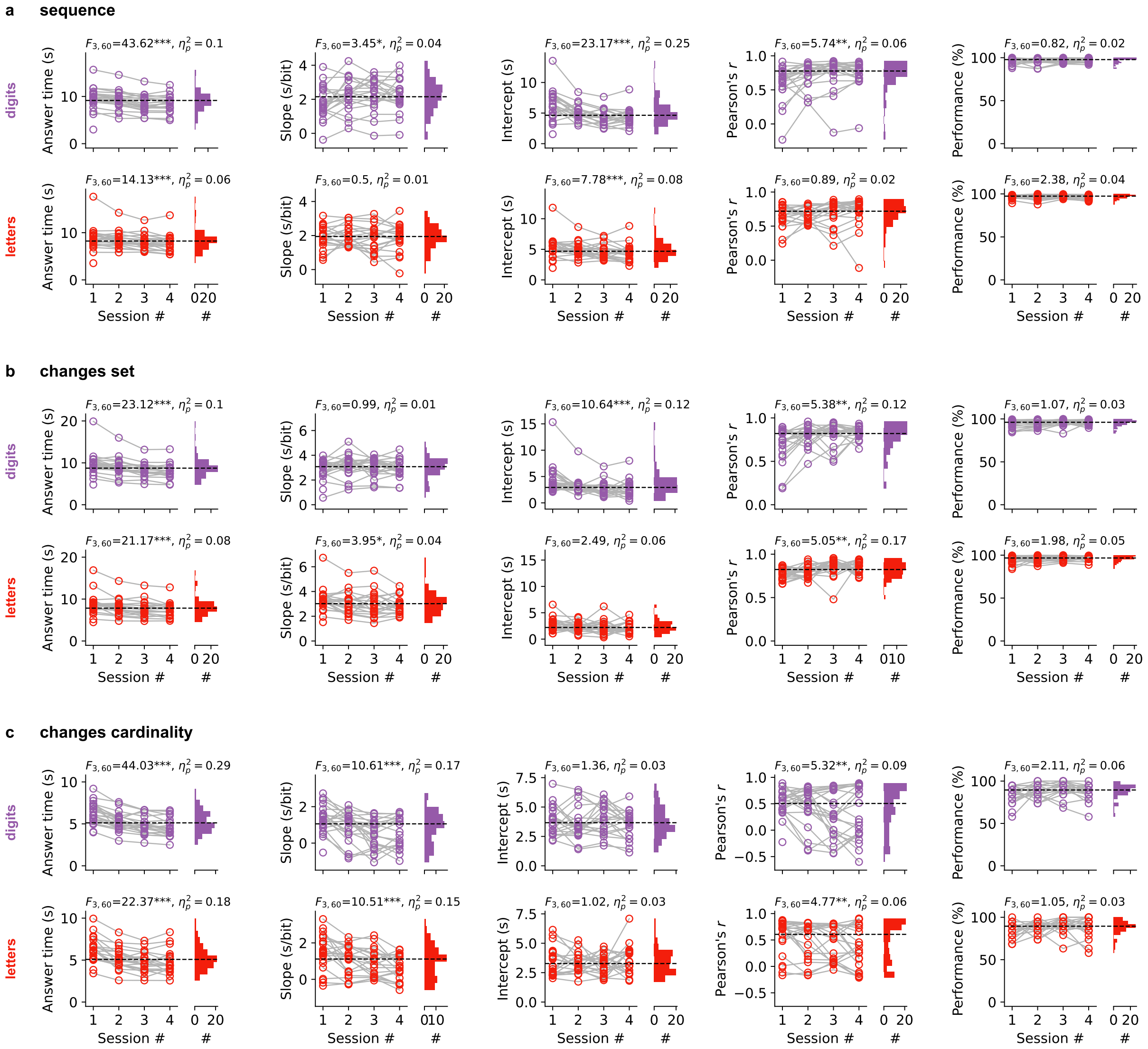

**Figure S7. Behavior in information processing experiment II.** Answer times and performances for all participants in information processing II. Visualization as in Fig. S5
.

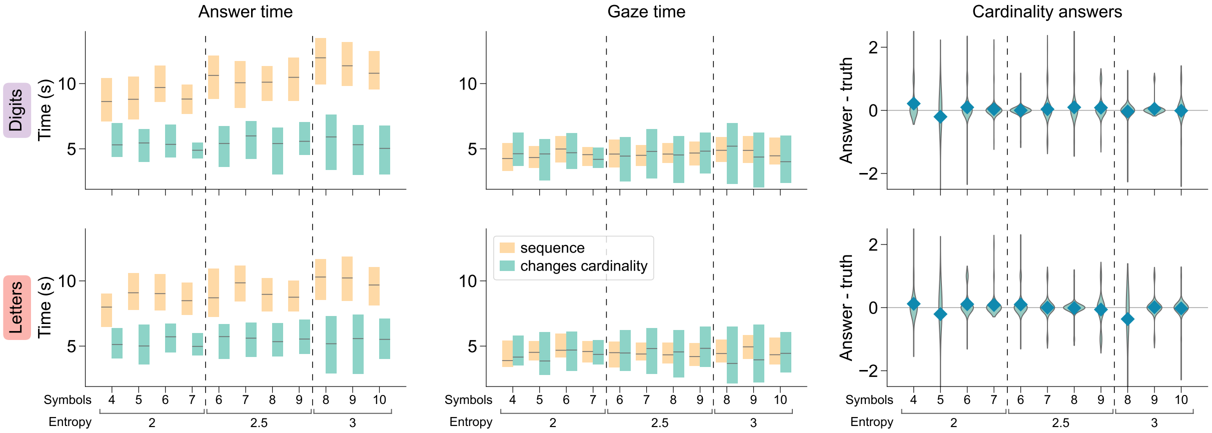

**Figure S8. Behavior in information processing experiment II: pooled answer times and answer errors.** Pooled answer times and answer errors for all participants in information processing II, visualized as the main text Fig. 2. The results for the Sequence task mirror the results in the information processing experiment Is (cf. Fig. 2c&d), whereas the Changes Cardinality task shows no modulation by entropy, neither in answer times nor answer errors.

.

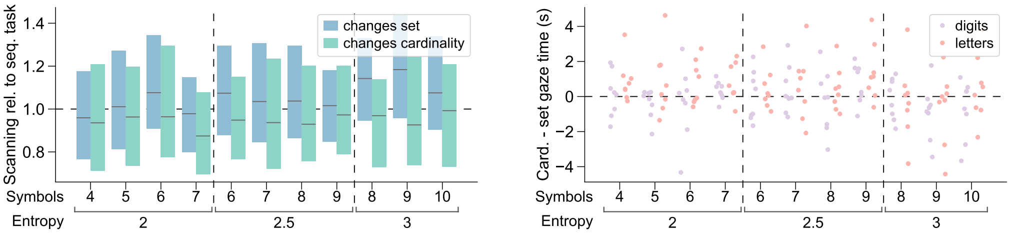

**Figure S9. Behavior in information processing experiment II: scanning and time differences.** Scanning length as well as time difference plots for the Changes Set and Changes Cardinality experiments as in Fig. 3d of the main document. Trajectory lengths of both tasks are roughly equal to the Sequence task and answer times are similar.

.

### Supplementary figures related to enter presses

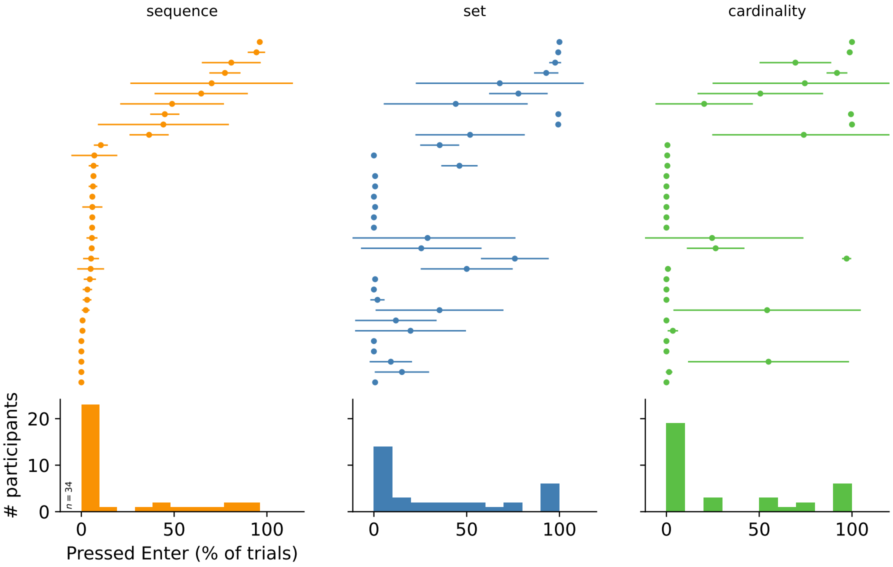

**Figure S10. Percentage of Enter presses in information processing experiment I.** Percent of trials in which participants pressed the enter key to finish the stimulus presentation before responding. Panels from left to right give data for the Sequence task, the Set task, or the Cardinality task. The upper part in each panel gives the percentage for each participant (mean ± SD). Participants are sorted according to mean percentage for the Sequence task. Lower parts give histograms.

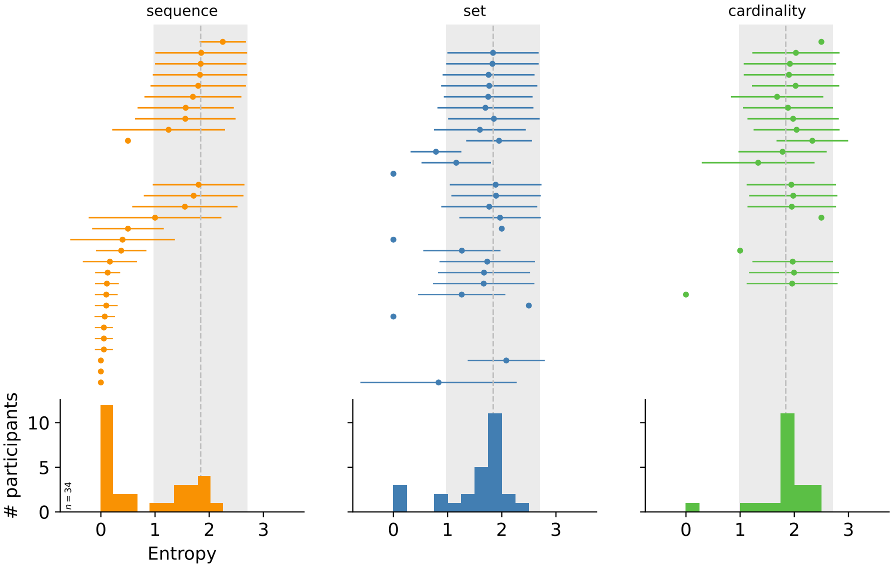

**Figure S11. Entropies in trials with enter presses in information processing experiment I.** Average entropy in trials in which participants pressed the enter key to finish the stimulus presentation before responding. Participants who seldomly pressed enter did so only at low entropies during the Sequence task. Participants who pressed enter often, did so across all entropies. Panels from left to right give data for the Sequence task, the Set task, or the Cardinality task. The upper part in each panel gives the entropy averaged across trials (mean ± SD across all four experimental sessions) for each participant. Participants are sorted according to mean percentage of enter presses for the Sequence task as in Fig. S10. Lower parts give histograms. Gray shading and gray dashed line give the theoretical average entropy ± SD for all stimulus sequences. Note the strong overlap with the results for participants who pressed enter often. If a dot is missing the participant did not press enter for this task type, in particular, for the Cardinality task.

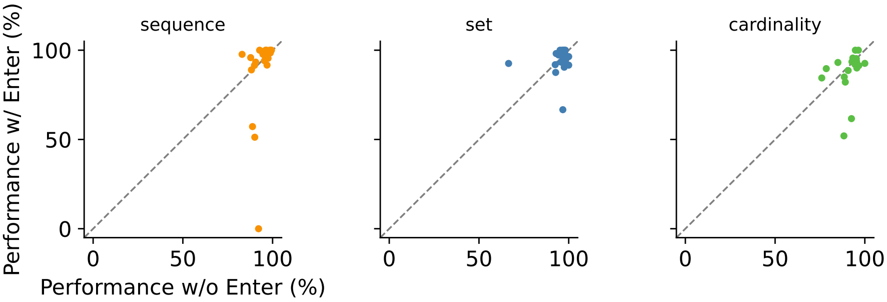

**Figure S12. Performance in trials with or without enter press.** Average correct performance for each participant in trials where enter was not pressed plotted against the performance when enter was pressed. One dot corresponds to one participant. Panels from left to right give data for the Sequence task, the Set task, or the Cardinality task.

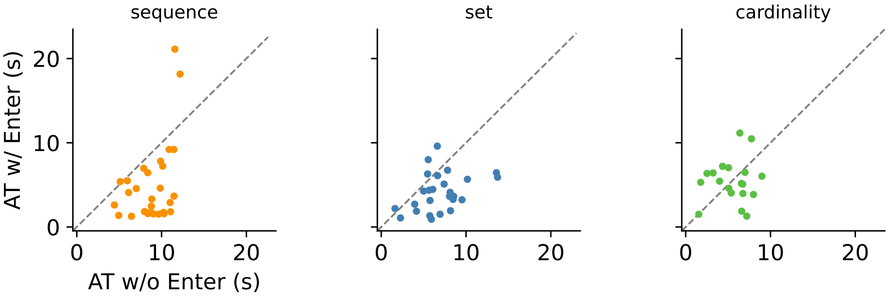

**Figure S13. Answer times in trials with or without enter press.** Average time for answering in trials where enter was not pressed plotted against the average time until enter was pressed. One dot corresponds to one participant. Panels from left to right give data for the Sequence task, the Set task, or the Cardinality task.

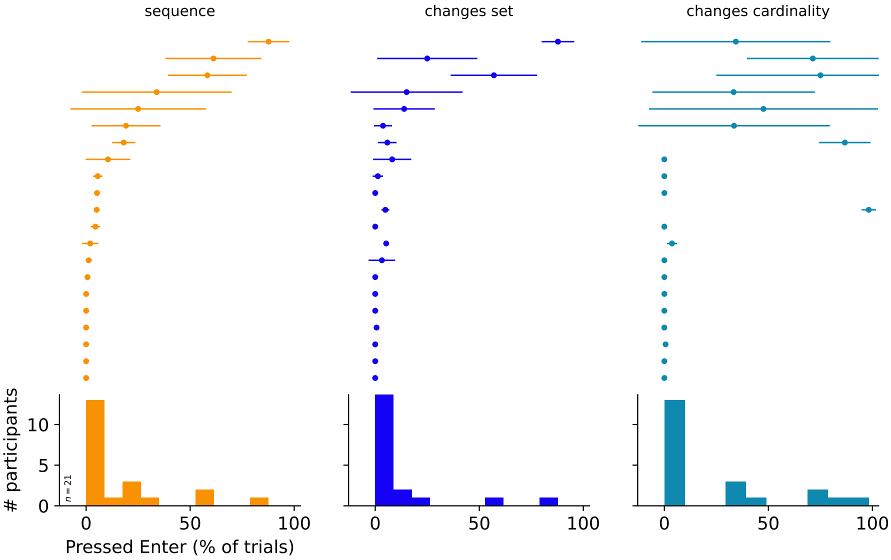

**Figure S14. Enter presses in information processing experiment II.** Figure similar to S10.

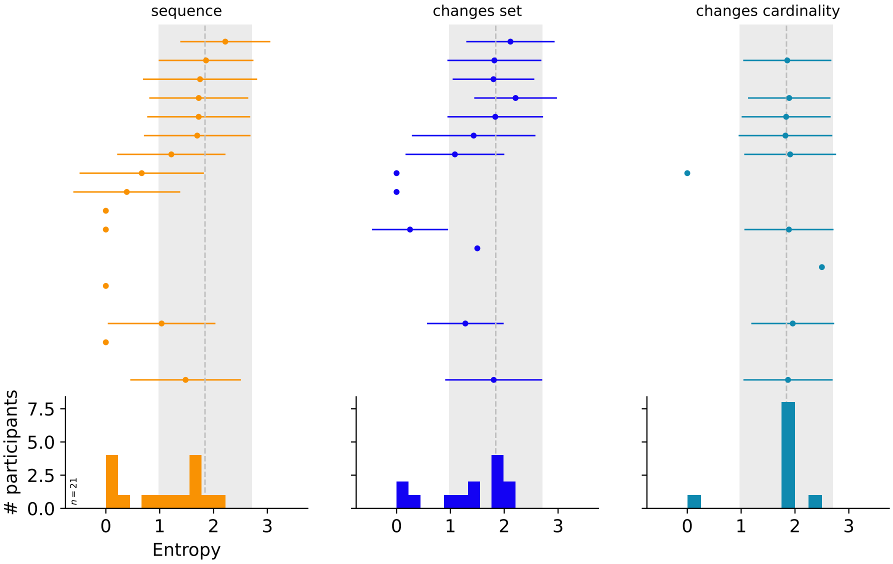

**Figure S15. Entropies in trials with enter presses in information processing experiment II.** Figure similar to S11.

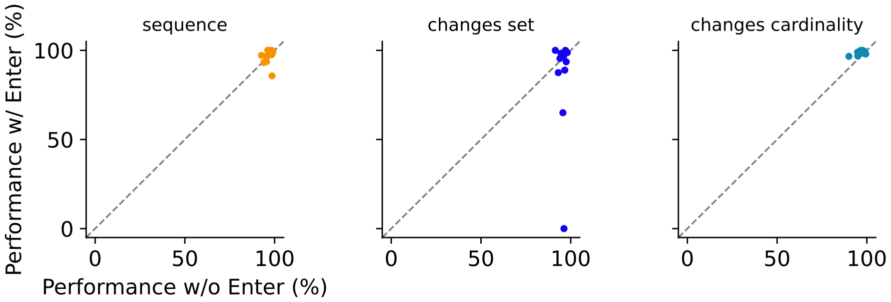

**Figure S16. Performance in trials with or without enter press in information processing experiment II.** Figure similar to S12.

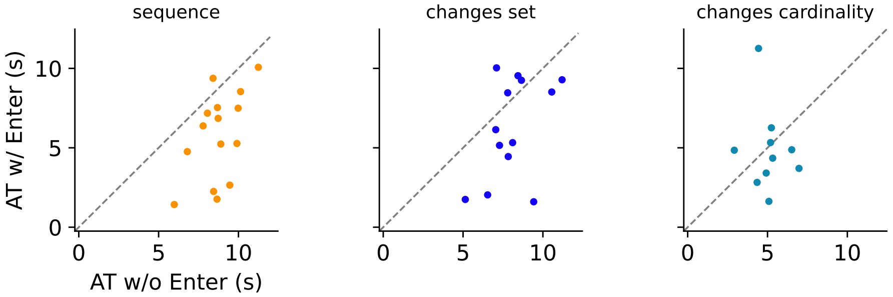

**Figure S17. Answer times in trials with or without enter press in information processing experiment II.** Figure similar to S13.
